# Direct HLA class I immunopeptidomics identifies recurrent, immunogenic canonical and cryptic peptides in Ewing sarcoma

**DOI:** 10.64898/2026.12.01.770600

**Authors:** Grace Huang, Natalia Plewa-Juraszek, Tima Shamekhi, Terry C. C. Lim Kam Sian, Erwin Tanuwidjaya, Gabriel Goncalves, Lynda Truong, Louise E. Ludlow, Ralf B Schittenhelm, Thomas G. P. Grünewald, Sabine Heitzeneder, Jason E. Cain, Pouya Faridi

## Abstract

Children and adolescents with metastatic or relapsed Ewing sarcoma have few effective treatment options, and the low somatic mutational burden of this cancer limits conventional neoantigen-directed immunotherapy. Whether other HLA-presented peptides are recurrently displayed in patient tumours, and whether they are immunogenic, has remained unclear. We profiled HLA class I peptides from seven Ewing sarcoma cell lines, with and without interferon-γ, and from 20 tumour specimens from 18 paediatric patients, searching canonical proteins, non-canonical open reading frames and reported fusion-associated neotranscripts. Across tumours, we identified 85,006 distinct HLA class I peptides. Candidates were prioritised by recurrence, overlap with healthy-tissue immunopeptidomic and expression references, and tumour-enriched expression. Recurrent canonical ligands included peptides from LIPI, NPW and PAX7, among them the PAX7-unique sequence SVDPVAGYQY, detected in three cell lines and five tumour specimens. Of the non-canonical repertoire, 174 recurrent peptides were not detected in the surveyed healthy-tissue reference, and 16 were found in both cohorts. Seven peptides mapped to four reported fusion-driven neotranscripts, two of them supported by synthetic-peptide spectral matching. Seven HLA-A*02:01-associated candidates (four canonical, three non-canonical) were tested by priming CD8 T cells from two healthy donors with peptide-pulsed autologous dendritic cells; all seven generated detectable peptide-specific populations, and restimulation induced cytokine production and CD107a mobilisation, with NEIL3, RBM11 and the cryptic TMEM60 peptide giving the strongest responses. Direct tumour immunopeptidomics therefore identifies recurrent canonical and cryptic HLA class I candidates that elicit functional CD8 T-cell responses, expanding the target space for shared HLA-directed immunotherapy in a low-mutational-burden childhood cancer.

**One Sentence Summary:** Immunopeptidomics of Ewing sarcoma tumours identifies recurrent canonical and cryptic HLA class I peptides that prime functional CD8 T cells.

## INTRODUCTION

Children and adolescents with metastatic or recurrent Ewing sarcoma have few effective treatment options. Although multimodal therapy has improved survival in localised disease, five-year survival in metastatic, relapsed or recurrent cases remains below 30% (*1*), with treatment-related morbidity highly prevalent among survivors (*2*). Developing more precise therapeutic approaches requires identifying molecular features that are both characteristic of Ewing sarcoma and accessible to treatment.

Ewing sarcoma is driven by FET::ETS fusion oncoproteins, most commonly EWSR1::FLI1, with EWSR1::ERG and EWSR1::FEV accounting for many remaining cases (*1, 3*). These transcription factors reprogram gene expression through mechanisms including GGAA microsatellite binding (*4, 5*), but remain difficult to target directly (*6*). The low somatic mutational burden of Ewing sarcoma also limits conventional mutation-derived neoantigens (*7, 8*). Earlier Ewing sarcoma vaccine and T cell approaches built on predicted fusion-derived epitopes did not establish durable antigen-specific responses (*9, 10*), underlining that prediction alone is an insufficient basis for target selection. However, the scarcity of mutation-derived neoantigens does not necessarily imply a limited repertoire of HLA-presented tumour antigens. Fusion-regulated proteins, alternative translation products and fusion-associated neotranscripts may provide additional sources of peptides for HLA-directed immunotherapy.

For a peptide-directed T cell therapy or cancer vaccine, expression of a gene or transcript alone is insufficient; candidate peptides must be processed and presented by HLA molecules on tumour cells and be capable of recognition by T cells (*11–13*). Several Ewing sarcoma-associated antigens, including LOXHD1, LIPI, PAPPA, STEAP1 and CHM1/CNMD, have been nominated as potential immunotherapeutic targets (*14–18*), but systematic evidence of their HLA presentation across primary patient tumours remains limited. Recent studies have also highlighted the potential contribution of cryptic antigens to the Ewing sarcoma immunopeptidome. Vibert and colleagues identified fusion-induced transcripts (*19*), Lalanne and colleagues established HLA-restricted T cell recognition of selected resulting peptides (*20*), and Broeils and colleagues described a wider cryptic proteome including HLA-presented neoproteins (*21*). Together, these findings suggest that unconventional antigen sources may expand the repertoire of potential therapeutic targets, although their recurrent presentation in patient tumours and their immunogenicity require further investigation.

The key translational challenge is therefore not simply to maximise the number of peptide identifications. It is to distinguish recurrent candidate ligands from largely patient-specific presentation, to relate candidate peptides to molecular types and HLA backgrounds, to evaluate potential healthy-tissue presentation, and to establish whether selected peptides can elicit antigen-specific T-cell responses. Canonical proteins can provide shared antigen sources but may also be expressed in normal tissues; alternative open reading frames (ORFs; non-canonical sources) may offer other candidates, although this origin does not establish tumour specificity (*22–25*). Fusion-associated neotranscripts represent a disease-linked subset of unconventional translation and were evaluated separately because of their mechanistic connection to Ewing sarcoma (*19, 21*). A direct immunopeptidomic approach addresses the necessary first step, whether a peptide is physically detected among HLA class I ligands, rather than inferring presentation from expression alone (*26, 27*). Combined with functional T-cell assays, this approach provides a means to prioritise naturally presented peptides with immunogenic potential.

Here, we performed HLA class I immunopeptidomic profiling of seven patient-derived Ewing sarcoma cell lines, with and without interferon-γ treatment, and of 20 paediatric tumour specimens (Fig. 1). We investigated the recurrence of canonical HLA ligands across fusion types, identified candidate antigens with limited evidence of healthy-tissue presentation, and characterised additional peptides derived from non-canonical ORFs and fusion-associated neotranscripts. We further evaluated the immunogenicity of selected HLA-A*02:01-associated canonical and cryptic peptides through in vitro priming of healthy-donor CD8 T cells and assessment of antigen-specific functional responses. By integrating direct tumour antigen presentation with functional immunogenicity testing, this study aims to expand the repertoire of candidate targets for shared HLA-directed immunotherapies in Ewing sarcoma.

**Fig. 1.**
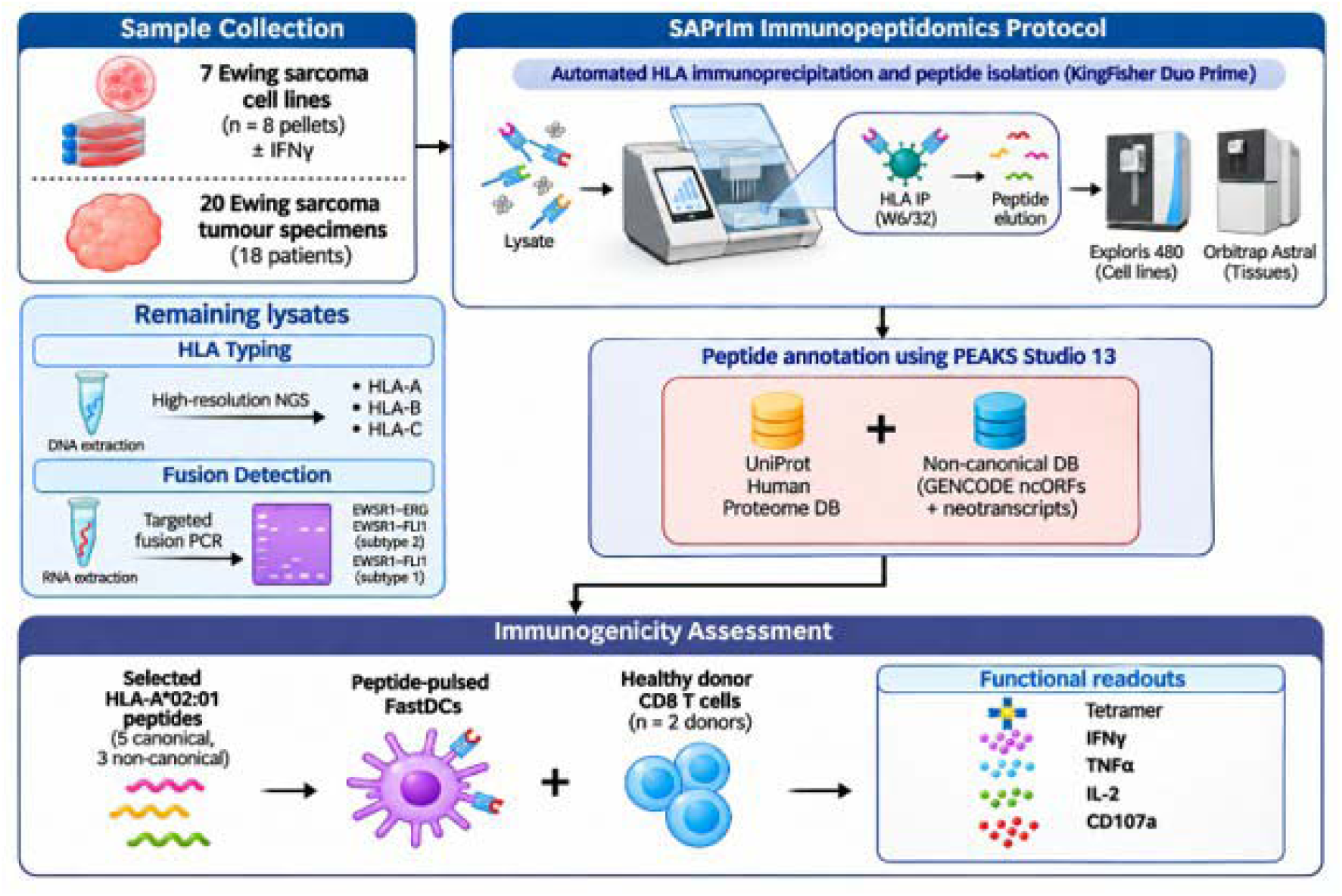
Immunopeptidomic and immunogenicity assessment workflow in Ewing sarcoma. Seven patient-derived Ewing sarcoma cell lines, cultured with or without interferon-γ (IFNγ), and 20 tumour specimens from 18 paediatric patients were analysed using the semi-automated SAPrIm immunopeptidomics workflow. HLA class I peptide complexes were isolated by immunoaffinity purification using the pan-HLA class I antibody W6/32 coupled to magnetic beads on the KingFisher Duo Prime platform. Eluted peptides were analysed by data-dependent acquisition on an Orbitrap Exploris 480 (cell lines) or data-independent acquisition on an Orbitrap Astral (tumour specimens). DNA and RNA recovered from the remaining lysates were used for high-resolution HLA typing and fusion variant detection, respectively. Mass spectrometry data were analysed using PEAKS Studio 13 against canonical, non-canonical and fusion-associated sequence databases. Seven selected HLA-A*02:01-associated peptides (four canonical and three non-canonical) were evaluated for immunogenicity by stimulating CD8+ T cells from two healthy donors with autologous peptide-pulsed dendritic cells (FastDCs). Antigen-specific T-cell responses were assessed by peptide-HLA tetramer staining, intracellular cytokine production (IFNγ, TNFα and IL-2) and CD107a mobilisation following peptide restimulation.

## RESULTS

### Deep HLA class I profiling reveals an extensive, cytokine-responsive peptide repertoire

To establish the HLA class I repertoire from which candidate targets could be selected, we analysed seven patient-derived Ewing sarcoma cell lines and 20 tumour specimens from 18 paediatric patients (Fig. 2A). Cell lines were profiled with and without interferon-γ (IFNγ) treatment, which upregulates HLA class I expression and antigen processing and induces immunoproteasome subunit expression, thereby remodelling and broadening the presented repertoire (*28–30*). Treatment with 100 IU/mL IFNγ for 72 hours significantly increased cell-surface HLA class I expression by 2.47- to 12.12-fold compared with untreated cells (P < 0.01) (Fig. 2B). More than 56% of detected peptides and 53% of source proteins were observed only after treatment. Nevertheless, 74% of peptides and 71% of source proteins seen in untreated cells remained detectable after addition of IFNγ (fig. S2). Cytokine exposure therefore expanded discovery in cell lines while retaining much of their baseline repertoire. Patient tumours were analysed independently to establish which candidates were detectable in clinical material without ex vivo stimulation.

**Fig. 2.**
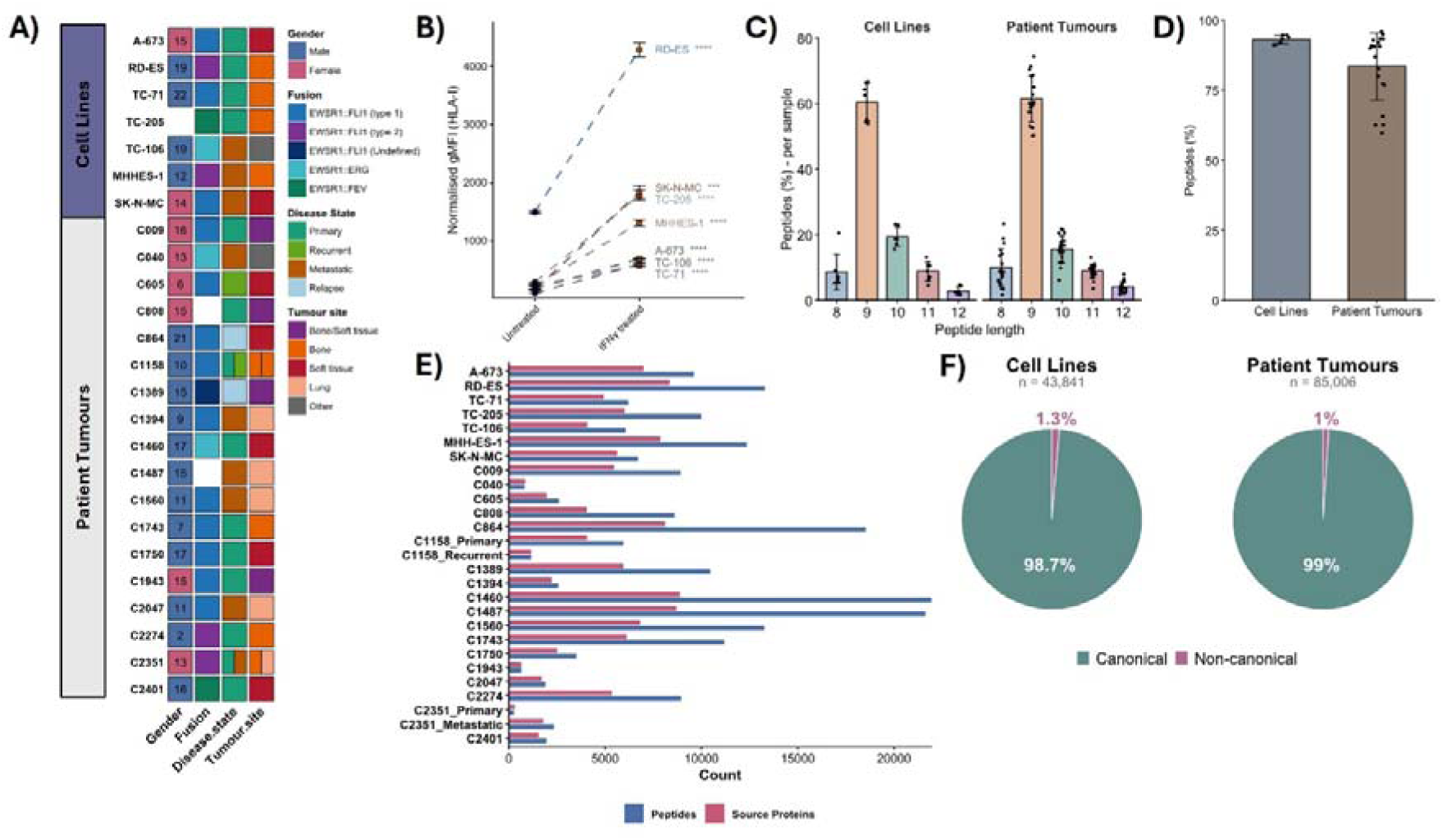
The HLA class I immunopeptidome of the Ewing sarcoma cohort. (**A**) Clinical and molecular characteristics of the patient-derived Ewing sarcoma cell lines (n = 7) and patient tumour tissues (n = 20) included in this study. Two patients (C1158 and C2351) contributed paired specimens collected at different time points, so the 20 specimens derive from 18 patients. (B) Treatment of cell lines with 100 IU/mL IFNγ for 72 hours increased surface HLA class I expression. Expression was measured with pan-HLA class I antibody (W6/32) and is presented as normalised geometric mean fluorescence intensity (stained over unstained). Each point represents one cell line, calculated as the mean of three replicates per condition from a single experiment. Untreated and IFNγ-treated conditions were compared using a paired two-tailed t test; **\***P < 0.001, P < 0.0001. (C) Length distribution of identified 8- to 12-mer peptides across the cell line and patient tumour cohorts. (D) Proportion of identified peptides assigned and predicted to bind the expressed HLA class I alleles of each sample using NetMHCpan 4.1 (eluted ligand rank at or below 2%). In (C) and (D), bars represent the mean percentage and error bars the standard deviation, and individual points represent each sample. (E) Number of identified 8- to 12-mer peptides and corresponding source proteins per sample. (F) Distribution of identified peptides between canonical and non-canonical source annotations.

The recovered peptides displayed expected HLA class I features, including predominance of nine-residue ligands and predicted binding to the respective sample’s HLA genotype (Fig. 2, C and D). Between 60% and 90% of identified peptides per sample were binders to at least one of the corresponding HLA class I alleles. Across the cohort, 43,841 unique peptides mapping to 10,877 reported source-protein accessions were identified in cell lines, and 85,006 unique peptides mapping to 14,231 accessions in tumours (Fig. 2E and tables S4 and S5). The repertoire was predominantly canonical, comprising 43,254 canonical and 587 non-canonical peptide sequences in cell lines, compared with 84,151 and 855, respectively, in tumours (Fig. 2F). Across the pooled cell-line dataset, 33,491 unique peptides were detected exclusively after IFNγ treatment and were absent from all untreated cell lines. Of these, 15,257 (45.6%) were also identified in at least one patient tumour specimen without ex vivo cytokine stimulation (tables S4 and S5).

### A shared canonical source-protein repertoire supports cross-subtype prioritisation

A candidate intended for use beyond an individual patient must be presented recurrently despite the molecular heterogeneity of Ewing sarcoma. We therefore first examined canonical source-protein detection across fusion groups: four in the cell-line cohort and five in the tumour cohort. In the tumour cohort, samples with EWSR1::FLI1 of undefined type or an unclassified fusion were combined into a single group (Others), so that the analysis was not limited to defined fusion variants. In the cell-line cohort, 2,185 source proteins were detected in all four groups, and 4,338 of 10,158 (42.7%) were detected in at least three. In the tumour cohort, 968 source proteins were detected in all five groups, and 7,584 of 13,181 (57.5%) were detected in at least three, including the Others group (Fig. 3A). These findings establish substantial overlap in the pool of presented source proteins, rather than proving that any particular peptide is fusion-independent or tumour-selective. Apparent fusion type-restricted proteins were enriched in the largest sampled fusion groups and could reflect sample size or analytical depth. The presence of a common repertoire nevertheless justified testing whether recurrent source proteins also met criteria relevant to target selection.

**Fig. 3.**
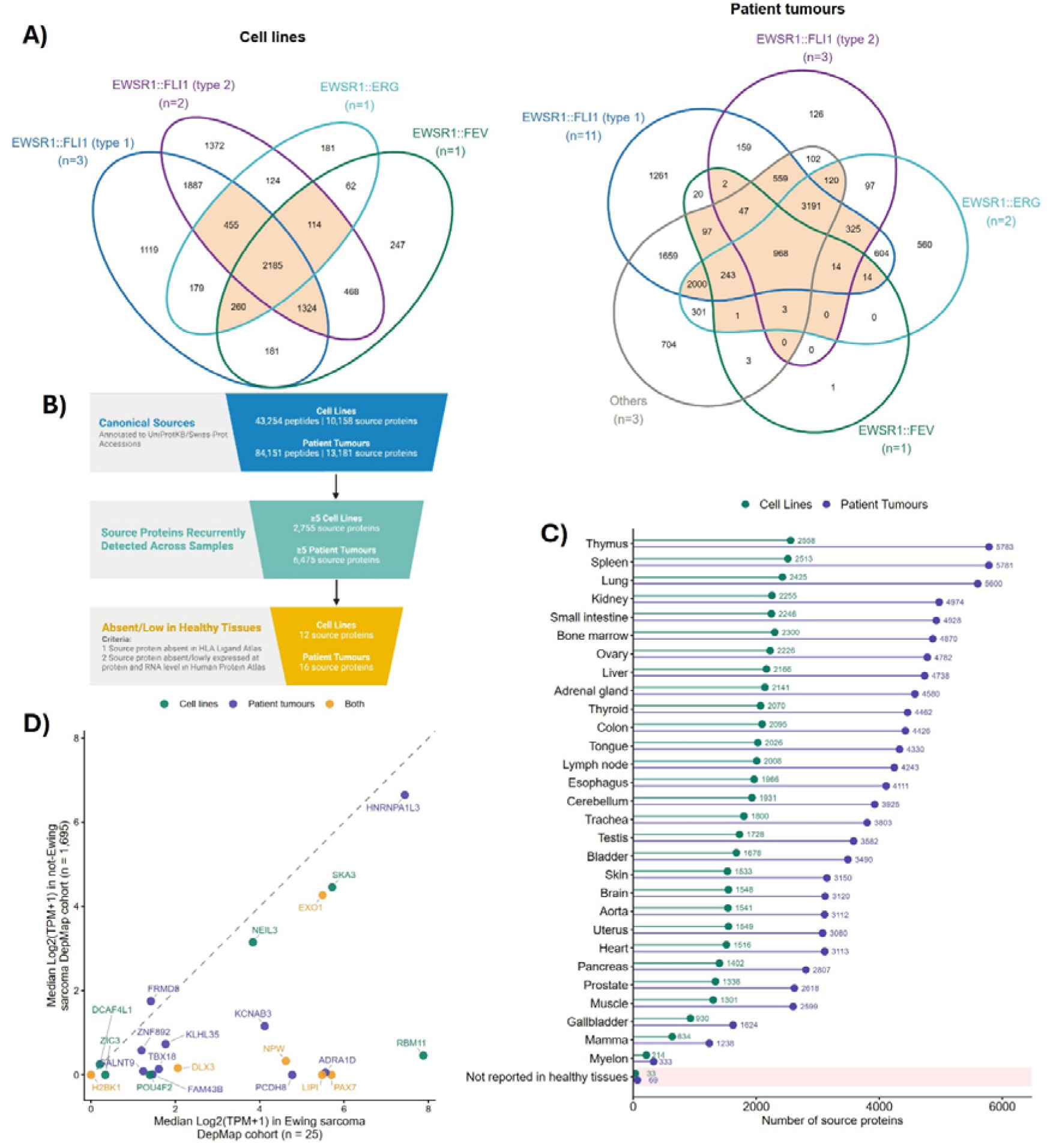
The canonical immunopeptidome of Ewing sarcoma contains recurrent candidate antigens with restricted healthy-tissue evidence. **(A)** Overlap of canonical source proteins detected across Ewing sarcoma fusion variants (EWSR1::FLI1 subtype 1, EWSR1::FLI1 subtype 2, EWSR1::ERG and EWSR1::FEV) in patient-derived cell lines and patient tumour tissues, showing the extent of shared antigen presentation across molecular subtypes. Regions shared by three or more groups are highlighted in orange. Specimens of unclassified fusion status or type are shown as one group (n = 3). (B) Target prioritisation workflow used to identify recurrent candidate canonical source proteins. (C) Assessment of recurrent canonical source proteins against the HLA Ligand Atlas healthy tissue dataset (15,262 source proteins across 29 tissues). The number of recurrent source proteins detected in each healthy tissue is shown and was used to evaluate potential tumour restriction. (D) Expression of recurrent candidate targets (n = 22) in the Ewing sarcoma DepMap cohort (n = 25 lines) compared with all other cancer lineages in DepMap (n = 1,695 lines), enabling prioritisation of candidates preferentially expressed in Ewing sarcoma.

### Recurrence and healthy-tissue evidence prioritise canonical candidate antigens

We applied the same prioritisation strategy independently to the cell-line and tumour datasets, so that candidate selection would not depend solely on cytokine-stimulated cell lines (Fig. 3B). Requiring source-protein detection in at least five samples retained 2,755 of 10,158 canonical proteins in cell lines and 6,475 of 13,181 in tumours. We next compared these recurrent proteins with the HLA Ligand Atlas, which comprises 29 benign tissue types (*31*). The greatest overlap occurred with thymus, spleen and lung (Fig. 3C), highlighting the importance of healthy-tissue assessment and the fact that high recurrence in cancer alone does not establish a favourable antigen target. A total of 33 recurrent source proteins from cell lines and 69 from tumours lacked matches in the reference dataset.

Absence from a healthy-tissue immunopeptidomic atlas is not proof of tumour specificity, because its tissue coverage, donor diversity, HLA genotypes and sensitivity are incomplete. We therefore examined protein and RNA expression in the Human Protein Atlas (*32*), and retained 22 candidates with low or restricted expression in the surveyed normal tissues (fig. S3 and table S6). Their relative enrichment in Ewing sarcoma was then assessed using DepMap (Fig. 3D) (*33*). This stepwise analysis reduced a large catalogue of presented proteins to a smaller group with recurrent presentation and more favourable, although still preliminary, evidence of tumour-enriched expression.

Three proteins (LIPI, NPW and PAX7) passed these prioritisation steps in both the cell-line and tumour cohorts and showed marked expression enrichment in Ewing sarcoma relative to other cancer lineages (log2 fold changes of 5.48, 5.70 and 4.28, respectively; Fig. 3D and table S7). NPW has previously been annotated as a tumour-associated antigen in a pan-cancer immunopeptidome atlas, where it was reported in breast cancer, glioblastoma, lung cancer, melanoma and meningioma (*34*); sarcomas were not represented in that atlas, so its presentation in Ewing sarcoma had not previously been assessed. Additional candidates included RBM11, which met the prioritisation criteria in cell lines, and ADRA1D and PCDH8, which emerged from the tumour cohort. Detection of candidate source proteins extended across multiple fusion groups and clinical disease states (Table 1), indicating that their presentation was not restricted to one sampled molecular subgroup.

**Table 1.** Canonical candidate source proteins prioritised in patient-derived Ewing sarcoma cell lines (n = 7) and patient tumours (n = 20). Prevalence is given as n/N, where n is the number of samples with at least one detected peptide from that source protein and N the number of samples in that fusion or disease state group, pooled across cell lines and patient tumours. Source proteins marked with a dagger passed the recurrence threshold and healthy tissue filtering independently in both cohorts.

| **Gene** | **Number of Cell Lines** | **Number of Patient Tumours** | **Number of associated peptides (pooled count)** | **Fusion<br>(combined prevalence in cell line and patient tumours (n/N))** | **Disease state<br>(combined prevalence in cell line and patient tumours (n/N))** |
|---|---|---|---|---|---|
| LIPI<sup>†</sup><br>(Q6XZB0) | 5 | 9 | 12 | EWSR1::FLI1 (type 1) (6/14)<br>EWSR1::FLI1 (type 2) (2/5)<br>EWSR1::FLI1 (undefined type) (1/1)<br>EWSR1::ERG (3/3)<br>EWSR1::FEV (1/2)<br>Other (1/2) | Primary (5/14)<br>Metastatic (7/9)<br>Recurrent/Relapse (2/4) |
| NPW<sup>†</sup><br>(Q8N729) | 6 | 6 | 18 | EWSR1::FLI1 (type 1) (5/14)<br>EWSR1::FLI1 (type 2) (3/5)<br>EWSR1-ERG (2/3)<br>EWSR1-FEV (1/2)<br>Other (1/2) | Primary (8/14)<br>Metastatic (3/9)<br>Recurrent/Relapse (1/4) |
| PAX7<sup>†</sup><br>(P23759) | 6 | 9 | 16 | EWSR1::FLI1 (type 1) (9/14)<br>EWSR1::FLI1 (type 2) (2/5)<br>EWSR1::FLI1 (undefined type) (1/1)<br>EWSR1::ERG (1/3)<br>Other (1/2) | Primary (7/14)<br>Metastatic (5/9)<br>Recurrent/Relapse (3/4) |
| RBM11<br>(P57052) | 5 | 4 | 4 | EWSR1::FLI1 (type 1) (3/14)<br>EWSR1::FLI1 (type 2) (2/5)<br>EWSR1::FLI1 (undefined type) (1/1)<br>EWSR1-ERG (2/3)<br>Other (1/2) | Primary (4/14)<br>Metastatic (3/9)<br>Recurrent/Relapse (2/4) |
| ADRA1D<br>(P25100) | 2 | 5 | 4 | EWSR1::FLI1 (type 1) (3/14)<br>EWSR1::ERG (2/3)<br>EWSR1::FEV (1/2)<br>Other (1/2) | Primary (3/14)<br>Metastatic (2/9)<br>Recurrent/Relapse (2/4) |
| PCDH8<br>(O95206) | 3 | 6 | 5 | EWSR1::FLI1 (type 1) (4/14)<br>EWSR1::FLI1 (type 2) (2/5)<br>EWSR1::ERG (1/3)<br>EWSR1::FEV (1/2)<br>Other (1/2) | Primary (4/14)<br>Metastatic (3/9)<br>Recurrent/Relapse (2/4) |

Importantly, the analysis identified actual peptide sequences, not just candidate source proteins. Twelve canonical peptides from LIPI, NPW, PAX7, PCDH8 and RBM11 were detected in both cohorts, and 8 of these peptides were detectable in untreated cell lines (Table 2). A particularly promising peptide was SVDPVAGYQY, detected in three (−/+ IFNγ) of seven cell lines and five of 20 tumour specimens. The peptide mapped uniquely to PAX7 and was assigned by genotype-informed binding prediction to HLA-A*01:01 and HLA-C*07:01, the alleles common to both the pooled cell line and tumour allele sets. It was not recorded in the Immune Epitope Database (IEDB) at the time of analysis, making it a previously unreported, naturally detected Ewing sarcoma candidate.

**Table 2.** Canonical candidate peptides presented in both patient-derived Ewing sarcoma cell lines (n = 7) and patient tumour tissues (n = 20). HLA assignments were generated with NetMHCpan 4.1 against the expressed genotype of each sample at an eluted ligand rank threshold of 2% or lower. Peptides marked with an asterisk are also assigned to PAX3 and cannot be attributed to PAX7 on peptide evidence alone. HLA alleles in bold were assigned in both the cell line and tumour cohorts. Reported HLA alleles are the alleles recorded for that peptide in the Immune Epitope Database (IEDB).

| **Gene** | **Peptide** | **Cell lines** | **Cell line<br>HLA alleles** | **Patient tumours** | **Tissue<br>HLA alleles** | **IEDB** | **Reported<br>HLA allele** |
|---|---|---|---|---|---|---|---|
| PAX7* | EVSTPLGQGR | MHH-ES-1<br>TC-71 | **HLA-A\*68:01** | C864<br>C1389<br>C1743 | HLA-A\*33:01<br>**HLA-A\*68:01** | Yes<br>(Melanoma) | HLA class I |
| PAX7 | GQNYPRTGF | RD-ES<br>TC-71 | **HLA-B15:01**<br>HLA-B44:02<br>HLA-B44:03 | C864 | **HLA.B15.01** | - | - |
| PAX7* | RENPGMFSW | TC-205 | HLA-B*40:01<br>HLA-B*44:02 | C1460 | HLA-A*24:292<br>HLA-B*44:03 | - | - |
| PAX7 | SVDPVAGYQY | A-673<br>MHH-ES-1<br>SK-N-MC | **HLA-A\*01:01**<br>HLA-A\*25:01<br>**HLA-C\*07:01** | C605<br>C1394<br>C1487<br>C1560<br>C1750_Primary | **HLA-A\*01:01**<br>HLA-A\*11:01<br>HLA-A\*30:02<br>HLA-A\*32:01<br>HLA-B\*35:08<br>HLA-C\*04:01<br>HLA-C\*05:01<br>**HLA-C\*07:01**<br>HLA-C\*08:02<br>HLA-C\*12:02 | - | - |
| PAX7* | VEKKIEEY | RD-ES | HLA-B*44:03 | C1487 | HLA-B*18:01 | Yes<br>(Melanoma) | HLA class I |
| LIPI | DSFRDLFIPR | MHH-ES-1 | **HLA-A\*68:01** | C1389 | **HLA-A\*68:01** | - | - |
| LIPI | SLDNFHFIGV | SK-N-MC<br>TC-106 | **HLA-A\*02:01** | C040<br>C1560<br>C1743<br>C2401 | **HLA-A\*02:01** | Yes | HLA-A*02:01 |
| LIPI | SVHIKNLL | SK-N-MC | **HLA-B\*08:01** | C1394<br>C1560 | **HLA-B\*08:01** | Yes | HLA-B*08:01 |
| NPW | FSGAGQRL | RD-ES<br>TC-106<br>TC-205 | **HLA-C\*03:03**<br>HLA-C\*03:04<br>HLA-C\*16:01 | C864 | **HLA-C\*03:03** | Yes<br>(Multiple myeloma) | HLA class I |
| RBM11 | RLYGRPINV | A-673<br>TC-106 | HLA-A*02:01<br>HLA-C*07:02<br>HLA-C*07:04 | C1487 | HLA-A*03:01<br>HLA-A*30:02<br>HLA-B*14:02<br>HLA-C*05:01 | - | - |
| RBM11 | TVFVGNLEAR | MHH-ES-1<br>TC-71 | **HLA-A\*68:01** | C864<br>C1389 | **HLA-A\*68:01** | - | - |
| PCDH8 | RLPDLQEIGV | TC-106<br>TC-205 | **HLA-A\*02:01** | C1743 | **HLA-A\*02:01** | - | - |
| PNMA2 | AYVLRLETL | RD-ES | **HLA-A\*24:02** | C1460<br>C2274 | **HLA-A\*24:02**<br>HLA-A\*24:292<br>HLA-C\*01:02 | - | - |
| PNMA2 | EVQGKGGVW | SK-N-MC | **HLA-A\*25:01** | C009 | **HLA-A\*25:01** | Yes<br>(Lung adenocarinoma, glioblastoma) | HLA-A*25:01<br>HLA class I |
| PNMA2 | SEVQGKGGVW | RD-ES | **HLA-B\*44:03** | C1460<br>C2274 | HLA-B\*44:02<br>**HLA-B\*44:03** | Yes<br>(Chronic lymphocytic Leukemia; Melanoma; Glioblastoma) | HLA-B*44:02<br>HLA class I |

Peptide-level source specificity matters for this nomination. Because PAX7 shares substantial sequence homology with PAX3, several detected sequences (EVSTPLGQGR, RENPGMFSW, VEKKIEEY and KLTEARVQV) cannot distinguish between those proteins. PAX3-derived assignments were also detected in the dataset. In contrast, SVDPVAGYQY and GQNYPRTGF mapped uniquely to PAX7 across the searched protein sequences. The PAX7 lead therefore rests on these source-resolved peptides rather than on shared PAX3/PAX7 sequence assignments.

### Previously proposed Ewing sarcoma targets provide a benchmark for the prioritised repertoire

We next asked whether the same tumour datasets recovered antigens previously described in Ewing sarcoma, providing context for the new nominations. LOXHD1 contributed ten peptides across four cell lines and ten across three tumours, with two shared peptides, including KMADVDISTV in two tumours (tables S4 and S5) (*14*). PAPPA, previously explored for allo-restricted TCR targeting (*15*), was represented by four peptides in three cell lines and 16 peptides in ten tumours, with ATYDGQFMK present in four tumours, although that peptide is also reported in the HLA Ligand Atlas (*31*). STEAP1 contributed peptides in two cell lines and one tumour, whereas a CNMD-derived peptide, FLSSKVLEL, was detected in one tumour but not in the cell lines.

The recovery of these independently nominated source proteins supports the biological relevance of the measured repertoire while showing that proposed antigens differ markedly in patient-tissue recurrence. LOXHD1 and PAPPA were relatively broadly detected in this cohort, whereas STEAP1 and CNMD did not meet the recurrence criterion used for candidate prioritisation. This comparison reinforces why direct presentation and recurrence must be examined together.

### Recurrent non-canonical ligands extend candidate discovery beyond annotated proteins

Having identified recurrent candidates with limited expression in healthy tissues from annotated proteins, we investigated whether translation outside canonical coding sequences provided additional HLA class I peptides. These peptides represented a small fraction of the total repertoire but included distinct classes of alternative ORFs. Individual samples yielded up to 221 non-canonical peptides in cell lines and 313 in tumour specimens (Fig. 4A and tables S8 and S9). Non-canonical peptides derived from upstream open reading frames (uORFs) were the largest source class, contributing 279 peptides in cell lines and 453 in tumours (Fig. 4B). Predicted HLA assignments spanned the alleles expressed across the cohort, with HLA-A*68:01 the most frequently assigned (199 peptides in cell lines and 249 in patient tumours; Fig. 4C), followed by HLA-A*03:01 and HLA-B*07:02.

**Fig. 4.**
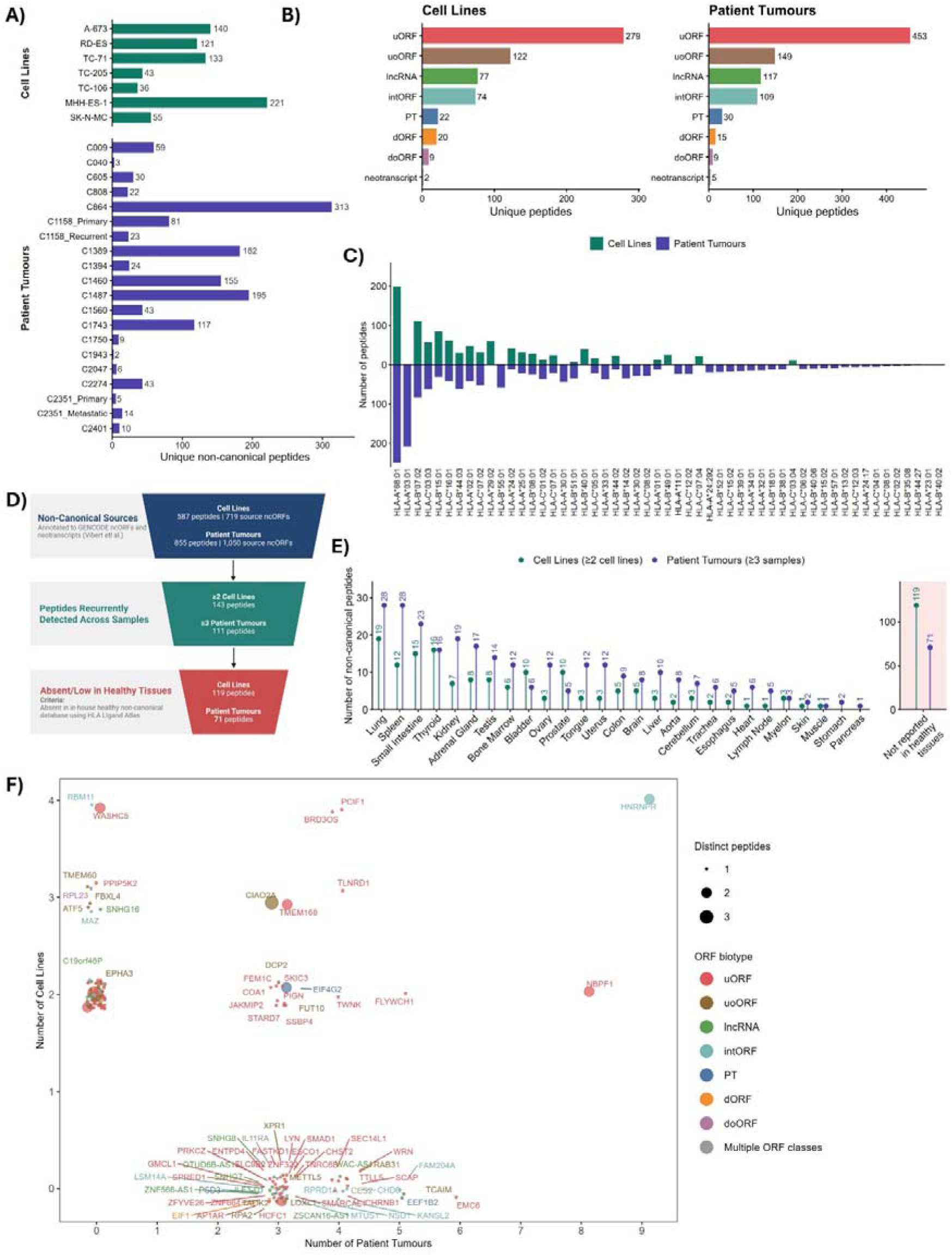
The non-canonical Ewing sarcoma immunopeptidome contains recurrent peptides derived from alternative open reading frames. (**A**) Number of unique non-canonical peptides identified per sample across the cohort. (B) Distribution of non-canonical peptides across alternative open reading frame (ORF) classes. (C) Distribution of non-canonical peptide assignments across the 53 HLA class I alleles expressed within the cohort. Peptide-HLA assignments were generated using NetMHCpan 4.1 and retained at an eluted ligand rank at or below 2%. (D) Filtering strategy used to prioritise recurrent non-canonical peptides. (E) Assessment of recurrent non-canonical peptides against the in-house non-canonical HLA Ligand Atlas reference (29 healthy tissues). The number of recurrent non-canonical peptides detected in each healthy tissue is shown. (F) Gene-level landscape of the 174 recurrent non-canonical peptides retained after healthy tissue filtering. The x axis is the number of patient tumours (n = 20) in which at least one peptide from that gene was identified and the y axis the number of cell lines (n = 7). Dot size indicates the number of distinct peptides per gene and colour indicates ORF biotype. lncRNA, long non-coding RNA; uORF, upstream ORF; uoORF, upstream-overlapping ORF; doORF, dual-coding ORF; intORF, internal ORF; dORF, downstream ORF; PT, protein-coding transcript.

Most non-canonical peptides were found in only one sample, 444 of 587 (76%) in the cell line cohort and 555 of 855 (65%) in the tumour cohort (fig. S4), suggesting that patient-specific detection predominated. For shared-target discovery, however, the recurrent minority were of greater interest, and these were prioritised using a strategy similar to that applied to annotated proteins. Because overlap was limited, we defined recurrence using permissive thresholds, requiring detection in at least two cell lines or in at least three tumour specimens. This yielded 143 recurrent peptides in the cell line cohort and 111 in the tumour cohort. Of these, 119 of 143 (83%) and 71 of 111 (64%), respectively, were not detected in an in-house non-canonical peptide reference derived from the healthy-tissue HLA Ligand Atlas (Fig. 4, D and E, and tables S10 and S11). This comparison does not establish tumour specificity, but it provides a rational means of identifying recurrent peptides for further testing.

Combining the two cohorts yielded 174 unique recurrent non-canonical peptides with no detection in the healthy reference, including 16 detected in both cell lines and patient tumours (Fig. 4F and table S12). These sequences mapped to 227 annotated alternative open reading frames associated with 161 genes; 19 genes were represented in both cohorts. Recurrent examples included ILMKEQLML from an HNRNPR-associated internal ORF (four cell lines and five tumours), MVAESPPRV from a BRD3OS-associated upstream ORF (four cell lines and four tumours) and AAADARNPL from a PCIF1-associated upstream ORF (four cell lines and four tumours). Although these candidates require validation of source, HLA restriction and normal-tissue presentation, their detection in multiple independent specimens shows that the non-canonical repertoire is not exclusively patient-specific.

### Fusion-driven neotranscripts reveal disease-linked HLA class I peptide candidates

We next examined antigen sequences arising from fusion-associated transcriptional programs rather than from conventional annotated proteins or the broader alternative ORF catalogue. Searching the 22 Ewing sarcoma neotranscripts reported by Vibert and colleagues (*19*) revealed seven HLA class I peptides mapping to four neotranscripts (Table 3). Five of these (SSHSSEKHIQR, TPGLKRSSL, YNSVGSVPR, DYNSVGSVPR and KILDYMENL) were detected in individual specimens. EPNPKIQKR from NG3.1 was identified in two independent tumours with different EWSR1::FLI1 types and assigned to HLA-A*33:01 by NetMHCpan (eluted ligand rank 0.17), and DIGLLQIRSW was detected in both a cell line and a tumour with an HLA-A*25:01 assignment. Three of the seven peptides (KILDYMENL, DYNSVGSVPR and YNSVGSVPR) had previously been identified by Lalanne and colleagues (*20*). Of these, KILDYMENL was taken forward for TCR immunogenicity and killing assays, in which it showed the greatest potential as a TCR T cell target (*20*), directly connecting neotranscript presentation in our patient-tumour dataset with prior functional work.

**Table 3.**
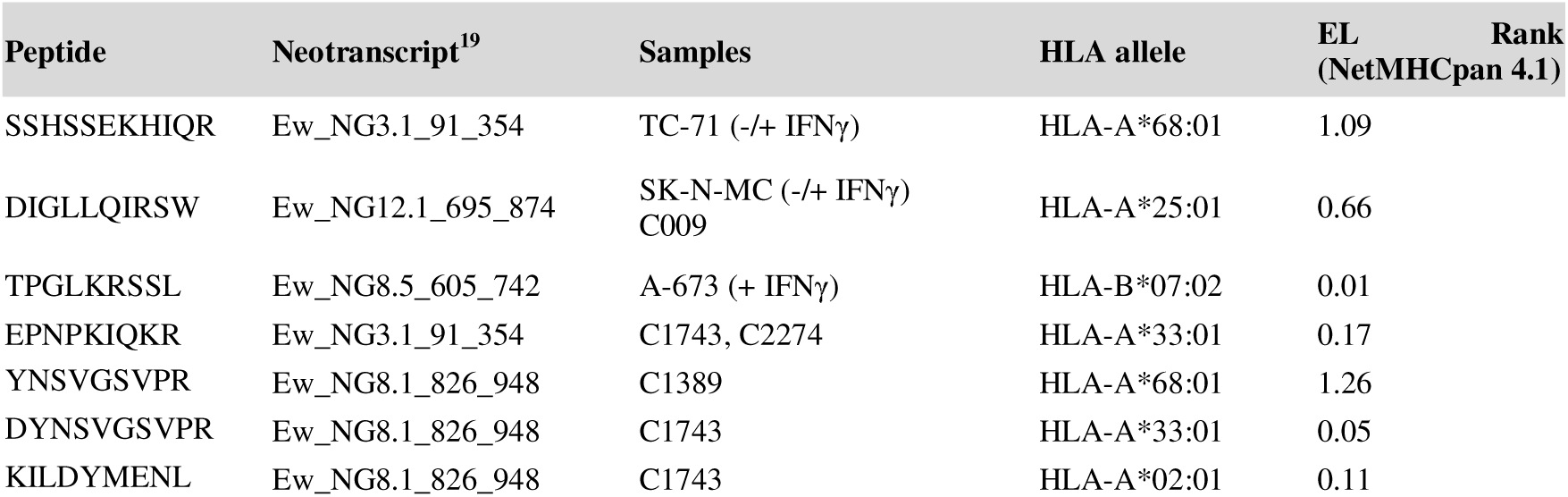
Neotranscript-derived peptides identified in Ewing sarcoma cell lines and patient tumour tissues. Peptides were identified by searching against the 22 Ewing sarcoma neotranscripts reported by Vibert et al. (*19*). Eluted ligand rank was calculated with NetMHCpan 4.1.

| **Peptide** | **Neotranscript<sup>19</sup>** | **Samples** | **HLA allele** | **EL Rank (NetMHCpan 4.1)** |
|---|---|---|---|---|
| SSHSSEKHIQR | Ew_NG3.1_91_354 | TC-71 (-/+ IFNγ) | HLA-A*68:01 | 1.09 |
| DIGLLQIRSW | Ew_NG12.1_695_874 | SK-N-MC (-/+ IFNγ)<br>C009 | HLA-A*25:01 | 0.66 |
| TPGLKRSSL | Ew_NG8.5_605_742 | A-673 (+ IFNγ) | HLA-B*07:02 | 0.01 |
| EPNPKIQKR | Ew_NG3.1_91_354 | C1743, C2274 | HLA-A*33:01 | 0.17 |
| YNSVGSVPR | Ew_NG8.1_826_948 | C1389 | HLA-A*68:01 | 1.26 |
| DYNSVGSVPR | Ew_NG8.1_826_948 | C1743 | HLA-A*33:01 | 0.05 |
| KILDYMENL | Ew_NG8.1_826_948 | C1743 | HLA-A*02:01 | 0.11 |

To support peptide identification independently of database matching, SSHSSEKHIQR and TPGLKRSSL were compared with synthetic reference peptides, and retention times and fragment-ion intensity profiles were concordant (fig. S5). Together, these observations provide targeted analytical support for a subset of the fusion-associated peptide assignments and extend evidence of presentation into independent patient material; they do not by themselves establish the peptides’ immunogenicity or tumour-exclusive expression.

### Genotype-informed predictions nominate diverse peptide-HLA combinations

The prioritised peptides showed a range of HLA assignments, from restriction to a single allele to assignment across multiple HLA-A, -B and -C alleles. To place these predicted assignments in a population context, we also estimated population coverage for each peptide, defined as the percentage of the world population carrying at least one assigned HLA class I allele, using the IEDB Population Coverage tool (*35*). The canonical lead SVDPVAGYQY was assigned by genotype-informed analyses to 11 alleles across both cohorts, with an estimated world coverage of 69.64% (fig. S6). In contrast, distinct LIPI peptides were associated with HLA-A*02:01 (SLDNFHFIGV; 39.08% world coverage), HLA-B*08:01 (SVHIKNLL; 10.55%) and HLA-A*68:01 (DSFRDLFIPR; 5.83%). The NPW peptide FSGAGQRL was assigned to HLA-C*03:03, HLA-C*03:04 and HLA-C*16:01, with an estimated combined coverage of 24.56%. Among the non-canonical candidates, ILMKEQLML, MVAESPPRV and AAADARNPL had predicted binding assignments spanning multiple HLA-A, -B or -C alleles, with ILMKEQLML and MVAESPPRV yielding the highest estimated world coverage among all prioritised peptides (71.01% and 87.89%, respectively). Although these estimates are based on predictions rather than experimentally validated HLA restriction, the broad assignment and coverage support these peptides as candidates for shared targeting and warrant experimental validation of HLA restriction.

### Canonical and non-canonical candidate antigens elicit CD8 T-cell responses

Candidate peptides have therapeutic value only if they can elicit immune responses in patients. Central tolerance limits T-cell responses against non-mutated self-antigens, and the immunogenicity of peptides from non-canonical sources as tumour antigens remains poorly characterised. To study whether candidate antigens identified in the Ewing sarcoma immunopeptidome are immunogenic, we selected seven HLA-A*02:01-restricted peptides that were found across several cell lines and tumour tissues, from both canonical (DC4L1, DLX3, NEIL3, RBM11) and non-canonically translated regions (TMEM60, ZFP91-CNTF, FLYWCH1), for further testing (Fig. 5A). NetMHCpan 4.1 predicted strong binding affinities to HLA-A*02:01 for all peptides, and we first assessed whether in vitro priming and weekly restimulation of CD8-positive T cells with peptide-pulsed, autologous dendritic cells (DCs) yields antigen-specific T cells (Fig. 5B). Tetramer staining showed that all peptides, both canonical and non-canonical, induced detectable antigen-specific populations, which expanded further after a second round of stimulation (Fig. 5C). Frequencies varied and were above 2% after the second stimulation for 2 of 4 canonical (NEIL3, RBM11) and 1 of 3 non-canonical (TMEM60) peptides. We also assessed by flow cytometry whether those T cells degranulate (CD107a staining) and produce the intracellular cytokines IL-2, IFNγ and TNFα in response to peptide stimulation (Fig. 5, D and E). All tested peptides induced functionally reactive T-cell populations at varying frequencies, which increased after the second stimulation. Consistent with the tetramer staining, RBM11 (canonical) and TMEM60 (non-canonical) were among the peptides that induced the highest frequencies of degranulating, cytokine-producing T cells after the second stimulation (TMEM60: IL-2 0.38%; IFNγ 1.16%; TNFα 2.52%; CD107a 4.23%; RBM11: 0.25%, 0.97%, 1.86% and 3.69%, respectively). T-cell responses were polyfunctional (Fig. 5E), eliciting distinct populations of double-positive cells across cytokine combinations.

**Fig. 5.**
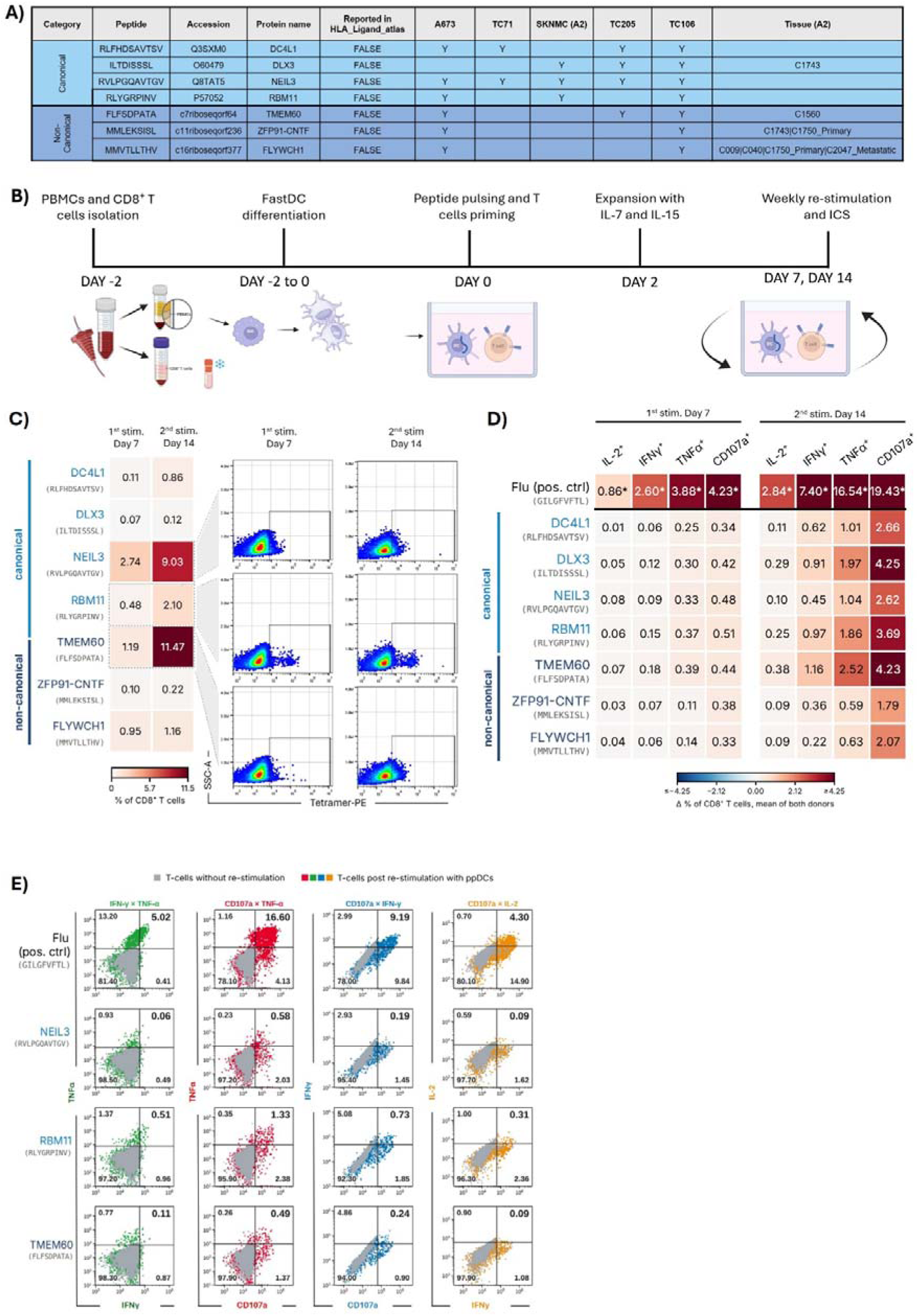
Ewing sarcoma immunopeptidome-derived candidate antigens elicit CD8 T-cell responses. **(A)** Canonical and non-canonical HLA-A*02:01-associated peptides that are absent from the healthy HLA Ligand Atlas and were detected across several Ewing sarcoma cell lines and patient-derived samples, selected for autologous dendritic cell-mediated T-cell stimulation in (B) to (E). (B) Schematic of antigen-specific stimulation used to prime human CD8+ T cells with autologous peptide-pulsed monocyte-derived dendritic cells (DCs). DCs were matured over 2 days (FastDCs), pulsed with 10 µM peptide and co-cultured with CD8+ T cells, before restimulation on day 7 with peptide-pulsed (pp) FastDCs. On days 7 and 14, T-cell responses were measured by flow cytometry (CD107a and intracellular staining for IFNγ, TNFα and IL-2) after brief (5 hour) restimulation with ppFastDCs. (C) Heatmap showing the percentage of tetramer-positive CD8 T cells after the first (day 7) and second (day 14) stimulation with ppFastDCs loaded with canonical (blue) and non-canonical (dark blue) peptide antigens. One experiment with two individual T-cell donors (DNR); numbers represent mean values of the two donors (left panel). Representative dot plots of one donor are shown in the right panel. (D) Heatmap showing the percentage of IL-2-, IFNγ-, TNFα- and CD107a-positive CD8 T cells after the first and second stimulation in comparison with the influenza-peptide positive control. Numbers represent the difference between conditions with and without brief restimulation and the mean values of the two donors. (E) Representative dot plots of data shown in (D) from NEIL3 (RVLPGQAVTGV), RBM11 (RLYGRPINV) and TMEM60 (FLFSDPATA)-stimulated CD8 T cells in comparison with the influenza (GILGFVFTL) positive control from one donor after the second stimulation. T-cell populations with brief (5 hour) restimulation (red, green, blue and yellow) and without (grey) are overlaid. Enlarged numbers indicate the percentage of double-positive CD8 T cells for the respective cytokine or marker within the gate.

Taken together, our data show that non-canonically translated peptides prime CD8 T-cell responses as effectively as canonical peptides. These findings support their further evaluation as therapeutic targets for Ewing sarcoma and highlight the value of immunopeptidomics-driven target discovery.

## DISCUSSION

In this study, we sought to identify recurrent HLA class I antigen candidates in paediatric Ewing sarcoma and to evaluate their potential for HLA-directed immunotherapy. By integrating immunopeptidomic profiling of patient-derived cell lines and primary tumour specimens, we identified recurrent peptides from three complementary antigen sources: canonical proteins, alternative non-canonical open reading frames and fusion-associated neotranscripts. Importantly, we demonstrated that selected canonical and cryptic peptides elicit antigen-specific CD8 T-cell expansion and functional responses after in vitro priming of healthy-donor T cells. In a malignancy with few conventional mutation-derived neoantigens (*7, 8*), these findings expand the landscape of potential targets for HLA-directed immunotherapy in Ewing sarcoma. A particular strength of our approach is the integration of untreated and IFNγ-stimulated cell lines with independently analysed patient tumours. IFNγ substantially expanded the detectable cell-line immunopeptidome, and 45.6% of peptides identified exclusively after stimulation were also detected in patient tumour specimens without ex vivo cytokine treatment. This supports the clinical relevance of cytokine-enhanced antigen discovery, which may reveal peptides otherwise missed under basal conditions because of low HLA class I expression or inflammation-associated changes in antigen processing, including immunoproteasome activity (*28–30, 36*).

The extensive overlap of canonical source proteins across different fusion variants suggests a shared pool of HLA class I antigen sources despite the molecular heterogeneity of Ewing sarcoma. This finding is consistent with the shared transcriptional programmes driven by EWSR1::FLI1 and related FET::ETS fusions (*37–39*), although source-protein overlap does not necessarily establish shared presentation of individual peptides, fusion dependence or tumour specificity. By prioritising recurrent source proteins with limited evidence of normal-tissue expression or HLA presentation, we identified LIPI, NPW and PAX7 in both the cell-line and patient-tumour datasets. The recovery of previously described Ewing sarcoma antigens, including LOXHD1 and PAPPA (*14, 15*), also provides a useful benchmark for evaluating newly nominated candidates in the context of established immunotherapeutic targets.

PAX7 is a reported downstream target of EWSR1::FLI1 and a proposed regulator of the Ewing sarcoma transcriptional programme (*40, 41*). At the peptide level, SVDPVAGYQY is a particularly informative candidate because it was detected in three cell lines and five tumour specimens and mapped uniquely to PAX7 rather than to the homologous PAX3 protein. This distinction is important because several other detected peptides are shared between PAX7 and PAX3 and therefore cannot be attributed to PAX7 alone. LIPI offers a complementary opportunity. Although previously described as an Ewing sarcoma-associated antigen (*18, 42*), we identified LIPI-derived peptides with predicted HLA-A*68:01 and HLA-B*08:01 assignments in addition to HLA-A*02:01. Together, these findings refine the characterisation of Ewing sarcoma-associated antigens at the peptide level, identifying source-specific sequences and additional peptide-HLA combinations for future functional evaluation.

The non-canonical repertoire revealed a different pattern. Peptides derived from alternative open reading frames accounted for only approximately 1% of tumour HLA class I identifications and were predominantly sample-restricted, consistent with the often transient and rapidly degraded nature of many alternative translation products (*43, 44*). Nevertheless, we identified 174 recurrent sequences that were not detected in the surveyed healthy-tissue immunopeptidomic reference. Of particular interest, 16 of these peptides were identified in both cell lines and patient tumours, including peptides associated with HNRNPR, BRD3OS and PCIF1. Their detection across independent specimens demonstrates that the cryptic immunopeptidome is not exclusively patient-specific and highlights the potential for identifying shared antigen targets beyond canonical proteins. However, absence from healthy-tissue immunopeptidomic references does not establish tumour specificity, given limitations in tissue representation, HLA diversity and analytical sensitivity. Similarly, assignment to alternative open reading frames requires further validation where sequence or source ambiguity remains. These findings identify a recurrent subset of cryptic HLA ligands that warrants further functional and safety evaluation.

Fusion-associated neotranscripts represent a third category of antigen sources with a direct mechanistic link to the disease-defining transcriptional programme of Ewing sarcoma. The seven peptides detected here mapped to previously described fusion-driven neotranscripts (*19*), including a sequence previously associated with HLA-restricted T-cell recognition and engineered TCR activity (*20*). These peptides were identified in samples harbouring EWSR1::FLI1 fusions, including both major fusion subtypes, but were not detected in the EWSR1::ERG- or EWSR1::FEV-positive samples examined. Although the limited representation of other fusion variants prevents definitive conclusions regarding fusion specificity, this observation suggests a potential association between the EWSR1::FLI1 transcriptional programme and the presentation of these antigens. Their detection in independent patient material extends previous evidence of HLA presentation. These findings complement the broader fusion-induced cryptic proteome recently characterised by Broeils and colleagues (*21*) and further support fusion-associated neotranscripts as a source of potential immunotherapeutic targets in Ewing sarcoma.

To evaluate the immunotherapeutic potential of the identified HLA class I antigens, we assessed the immunogenicity of selected canonical and non-canonical peptides. All seven HLA-A*02:01-associated candidates elicited detectable antigen-specific CD8 T-cell populations after in vitro priming of healthy-donor T cells, with functional responses demonstrated by cytokine production and CD107a mobilisation. Particularly encouraging were the responses against NEIL3, RBM11 and the non-canonical TMEM60-associated peptide. The strong response to TMEM60 is especially noteworthy, supporting growing evidence that peptides derived from non-canonical translation can serve as immunogenic T-cell targets, as previously demonstrated in other cancers (*25, 27, 45*). Although the magnitude of responses varied between candidates, these findings demonstrate that the Ewing sarcoma immunopeptidome contains both canonical and cryptic peptides capable of eliciting functional CD8 T-cell responses, supporting their further investigation as targets for HLA-directed immunotherapy.

Our study has several limitations. T-cell responses induced by peptide-pulsed dendritic cells do not establish recognition and killing of Ewing sarcoma cells presenting these antigens endogenously, particularly given the variable HLA class I expression reported in this disease (*28*). The immunogenicity experiments used two healthy donors and a single HLA-A*02:01 background, and HLA restriction was predicted rather than experimentally confirmed. The two cohorts were acquired on different instruments under different acquisition regimes, so absolute identification numbers are not directly comparable and all cross-cohort comparisons were restricted to shared peptide and source-protein identity. Peptide detection in bulk tumour specimens cannot be attributed exclusively to malignant cells, and absence from healthy-tissue immunopeptidomic references does not establish tumour specificity. Before clinical translation, candidate peptides will require experimental confirmation of HLA restriction, demonstration of T-cell recognition of endogenously presented peptide on tumour cells, and systematic normal-tissue safety assessment, including evaluation of expression in tissues not represented in current immunopeptidomic atlases.

Direct profiling of patient tumours revealed canonical, cryptic and fusion-associated peptides with predicted peptide-HLA combinations spanning diverse, commonly occurring HLA class I alleles, and selected candidates from both canonical and non-canonical sources elicited functional CD8 T-cell responses. By integrating direct antigen presentation, recurrence in patient tumours and functional immunogenicity, rather than relying on computational prediction alone, this study provides a foundation for developing shared HLA-directed immunotherapies across diverse HLA backgrounds in Ewing sarcoma and other low-mutational-burden cancers.

## MATERIALS AND METHODS

### Study design

This study was designed to establish which HLA class I peptides are recurrently presented in paediatric Ewing sarcoma and whether selected candidates are immunogenic. Two independent discovery cohorts were analysed: seven patient-derived Ewing sarcoma cell lines, each profiled with and without IFNγ treatment, and 20 snap-frozen tumour specimens from 18 paediatric patients. No formal sample-size calculation was performed; all available biobank specimens meeting tissue-quantity requirements were included, and no specimens or data were excluded after acquisition. Peptide identifications were filtered at a 1% false discovery rate, and candidate prioritisation followed pre-specified criteria applied independently to each cohort: recurrence across samples, absence from or limited representation in healthy-tissue immunopeptidomic and expression references, and tumour-enriched expression. Immunogenicity was assessed in a single experiment using CD8 T cells from two HLA-A2-positive healthy donors, with each donor analysed separately and values reported as the mean of the two donors. Flow cytometric quantification of HLA class I expression was performed in triplicate. Investigators were not blinded, since the primary readouts were mass spectrometric identifications and flow cytometric frequencies. Human tumour specimens were obtained under Human Research Ethics approvals 33207 and RES-20-0000-715A (The Royal Children’s Hospital and Murdoch Children’s Research Institute) and an executed material transfer agreement.

### Cell culture

Patient-derived Ewing sarcoma cell lines A-673, MHH-ES-1, RD-ES, SK-N-MC, TC-71, TC-106 and TC-205 were cultured in DMEM supplemented with 10% heat-inactivated fetal bovine serum, 1 mM sodium pyruvate and 1% penicillin/streptomycin at 37°C in 5% CO2. A-673, RD-ES, TC-71, TC-205 and SK-N-MC were provided by Professor Gerald P. Linette (University of Pennsylvania); TC-106 was obtained from the Children’s Oncology Group, and MHH-ES-1 from the German Collection of Microorganisms and Cell Cultures GmbH (DSMZ).

### Flow cytometry of HLA class I expression

Cells were treated with 100 IU/mL IFNγ (SinoBiological) for 72 hours in triplicate and stained with APC anti-human HLA-A, B, C (clone W6/32, BioLegend, 311410) alongside untreated cells. Data were acquired on an LSR-Fortessa X20 (BD Biosciences) at the Monash Health Translation Precinct FlowCore facility and analysed in FlowJo v10. HLA class I expression was quantified as geometric mean fluorescence intensity normalised to unstained control.

### Patient tumour specimens

Snap-frozen Ewing sarcoma specimens were obtained from the Children’s Cancer Centre Biobank at The Royal Children’s Hospital and Murdoch Children’s Research Institute. Twenty specimens from 18 paediatric patients were included. Two patients contributed paired specimens: C1158 (primary and recurrent) and C2351 (primary and metastatic). Peptide and source protein recurrence counts treat each specimen independently; where a candidate was detected only in the two specimens of a single patient, this is noted. Clinical and molecular characteristics are summarised in Fig. 2A and table S1.

### DNA extraction and HLA typing

Genomic DNA was extracted using the DNeasy Blood and Tissue kit (Qiagen). For tumour specimens, genomic material retained after tissue lysis during immunopeptidomics preparation was used. High-resolution next-generation sequencing-based HLA typing was performed by Australian Red Cross Lifeblood (Melbourne, Australia).

### Fusion genotyping

RNA was extracted using the RNeasy Mini Kit (Qiagen) and reverse transcribed with the High-Capacity RNA-to-cDNA kit (Applied Biosystems). For tumour specimens, RNA was recovered from lysates remaining after immunoprecipitation. Fusion-specific PCR for EWSR1::FLI1 type 1, EWSR1::FLI1 type 2 and EWSR1::ERG used OneTaq Hot Start 2x Master Mix (New England Biolabs); cycling conditions and primers, adapted from Orth et al. (*46*), are in tables S2 and S3. Products were resolved on 1.5% agarose and imaged on an iBright system (Thermo Fisher Scientific). Fusion status is shown in fig. S1.

### Isolation of HLA class I bound peptides

HLA class I peptides were isolated using an adapted SAPrIm workflow (*47*). Cell lines were expanded to approximately 1 × 10^8 cells and treated with 100 IU/mL IFNγ or left untreated for 72 hours before harvest and snap freezing. Tumour specimens of up to 50 mg were pulverised using a TissueLyser (Qiagen). Samples were lysed in 500 µL buffer containing 1% CHAPS, 40 mM Tris-HCl, 150 mM NaCl, 1x Halt protease and phosphatase inhibitor cocktail and 10 mM 2-chloroacetamide for 1 hour at 4°C. Clarified lysates were pre-cleared on MagResyn Protein A MAX magnetic beads for 1 hour at 4°C.

HLA-peptide complexes were captured on W6/32-conjugated MagResyn Protein A MAX beads and processed on a KingFisher Duo Prime platform. For tumour specimens, antibody was crosslinked with 10 mM dimethyl pimelimidate for 1 hour and quenched in 50 mM Tris. Complexes were eluted in 10% acetic acid and peptides purified on C18 resin. Cell line peptides were fractionated by sequential acetonitrile elution (5%, 10%, 15%, 20%, 25%, 28%) and pooled as 5+20%, 10+25% and 15+28%; tumour peptides were eluted in a single 28% acetonitrile step. Eluates were dried and stored at −80°C, then reconstituted in 9 to 10 µL of 2% acetonitrile, 0.1% TFA and quantified on a NanoDrop OneC spectrophotometer.

### Mass spectrometry

Cell line peptides were analysed by data-dependent acquisition on an Orbitrap Exploris 480 coupled to an UltiMate 3000 RSLC nano system, using a trap-elute configuration with Acclaim PepMap 100 C18 trap (50 mm × 300 µm) and analytical (50 cm × 75 µm) columns. Peptides were eluted over 90 minutes from 6% to 36% buffer B (80% acetonitrile, 0.1% formic acid) at 0.25 µL/min, with a 99% wash at 103 minutes. MS1 spectra were acquired at 350 to 1700 m/z, resolution 120,000, RF lens 40%, AGC target 250% and maximum injection time 50 ms, with a 1.5 s cycle. Precursors of intensity at least 1.0e3 and charge 1 to 4 were isolated in a 1.1 m/z window with 10 ppm tolerance and 10 s dynamic exclusion, fragmented by HCD at 30% normalised collision energy (NCE) and measured at resolution 15,000, first mass 110 m/z, AGC target 200% and maximum injection time 100 ms.

Tumour peptides were analysed by data-independent acquisition on an Orbitrap Astral coupled to a Vanquish Neo UHPLC, using direct injection onto an Aurora Elite 15 cm × 75 µm C18 column at 50°C. Peptides were eluted over a linear gradient of 20.5 minutes from 4% to 34% buffer B at 0.4 µL/min. MS1 spectra were acquired at 350 to 800 m/z, resolution 240,000, RF lens 45%, AGC target 800% and maximum injection time 50 ms. MS2 used 3 m/z isolation windows, HCD set at 26% NCE, and detection at 100 to 1000 m/z on the Astral analyser with standard AGC target and 10 ms maximum injection time.

The two cohorts were acquired on different instruments under different acquisition regimes, and the cell line cohort alone was fractionated and IFNγ stimulated. Absolute identification numbers are therefore not directly comparable between cohorts, and all cross-cohort comparisons in this study are restricted to shared identity of peptides and source proteins rather than to differences in yield, depth or class proportions.

### Database searching

Data were processed in PEAKS Studio 13 (Bioinformatics Solutions) using separate workflows for data-dependent and data-independent acquisition. For cell lines, all fractions of a given sample were grouped, and untreated and IFNγ-treated conditions of each line analysed together, with each line analysed independently. Parameters were as follows: enzyme none, instrument Orbitrap (Orbi-Orbi), fragmentation HCD, acquisition DDA. DeepNovo Peptidome analysis used 10 ppm precursor and 0.02 Da fragment tolerance, with de novo sequencing preceding database search against UniProtKB/Swiss-Prot human reviewed entries (downloaded 6 July 2023), supplemented with the 22 neotranscripts and neopeptides reported by Vibert et al. (*19*). A curated GENCODE v45 non-canonical ORF catalogue adapted from Chothani et al. (*48*) was specified as the non-canonical database for secondary search. Peptide length was restricted to 7 to 15 residues. Variable modifications were deamidation (NQ), oxidation (M), cysteinylation, phosphorylation (STY) and carbamidomethylation (C). Identifications were filtered at a 1% peptide-level false discovery rate.

Data-independent acquisition files were analysed individually with enzyme none, instrument Orbitrap (Astral), fragmentation HCD and acquisition DIA, against the same databases, with the non-canonical catalogue incorporated as a contaminant database. Peptide length and modification settings were as above, and peptides were filtered at a 1% precursor-level false discovery rate.

### Peptide filtering and HLA assignment

Unique peptides of 8 to 12 residues identified by database search were retained. Where a peptide mapped to multiple source proteins, all accessions reported by PEAKS were retained, and peptides mapping to both canonical and non-canonical sources were assigned to the canonical source. HLA binding was predicted with NetMHCpan 4.1 against the sample-specific genotype, and peptides with eluted ligand rank of 2% or lower were classified as binders (*49*).

### Reference databases for prioritisation

The HLA Ligand Atlas and Human Protein Atlas were used as healthy tissue references (*31, 32*). A healthy non-canonical peptide reference was generated by reanalysis of HLA Ligand Atlas data against the curated GENCODE non-canonical ORF catalogue (*48*). DepMap Expression Public 26Q1 was used to compare target expression in Ewing sarcoma with other lineages (*33*). Population coverage was estimated with the IEDB Population Coverage tool (*35*).

### Spectral matching against synthetic peptides

Two previously unreported neotranscript-derived peptides were validated against synthetic peptides. Unlabelled (light) synthetic peptides were obtained from Mimotopes (Melbourne, Australia), resuspended in 100 µL of 20% DMSO and pooled to give a working stock of 10 mM per peptide. Synthetic peptides were analysed on an Orbitrap Exploris 480 and searched in PEAKS Studio 13 using the same DDA workflow as for the immunopeptidomics samples. Spectra of the eluted and synthetic peptides were manually matched in PEAKS by charge state, m/z, retention time and b- and y-ion concordance. The refined MS2 spectra were exported as MGF files and used to generate mirror plots.

### Generation of monocyte-derived dendritic cells

Human peripheral blood mononuclear cells (PBMCs) were isolated from leukocyte reduction system (LRS) cones of HLA-A2-positive healthy donors obtained from Stanford Blood Center using Lymphoprep medium (STEMCELL) according to the manufacturer’s protocol. For monocyte-derived DC generation, PBMCs were plated at 20 × 10^6 cells in 2 mL DC medium (CellGenix serum-free medium plus 1% GlutaMAX) per well in 6-well tissue-culture plates and incubated at 37°C for 90 minutes to allow monocyte adherence. Non-adherent cells and medium were then carefully removed by pipetting, and adherent cells were supplied with 2 mL fresh DC medium per well and incubated for a further 60 minutes at 37°C. Following the second adherence step, non-adherent cells were removed and replaced with 3 mL DC medium supplemented with 800 IU/mL granulocyte-macrophage colony-stimulating factor and 1,000 IU/mL IL-4 (Peprotech). Cells were incubated for 24 hours at 37°C. Cultures were then supplemented with 10 ng/mL TNFα, 10 ng/mL IL-1β, 1,000 IU/mL IL-6 and 1 µg/mL prostaglandin E2 (Peprotech). FastDC cultures were incubated for an additional 24 hours at 37°C before use. On the day of co-culture, mature FastDCs were harvested and resuspended in DC medium containing 10 µM peptide and incubated for 2 hours at 37°C in 24-well low-attachment cluster plates (Costar, Corning). After peptide loading, DCs were washed and resuspended in CTL medium (RPMI 1640 and AIM-V medium mixed at a 1:1 ratio, supplemented with 10% heat-inactivated human AB serum (BIOVIT) and 1% GlutaMAX).

### CD8 T cell isolation and co-culture with peptide-pulsed autologous FastDCs

CD8 T cells were obtained from the LRS cone of HLA-A2-positive healthy donors using the RosetteSep CD8 T cell enrichment kit according to the manufacturer’s instructions (STEMCELL, 15023). CD8 T cells were co-cultured with peptide-pulsed FastDCs at a 5:1 ratio (1 × 10^6 T cells and 0.2 × 10^6 DCs in 2 mL CTL medium per well in 24-well tissue-culture plates). CTL medium was supplemented with IL-21 at a final concentration of 30 ng/mL. Co-cultures were maintained at 37°C for 48 hours, after which medium was supplemented with IL-7 and IL-15. On days 7 and 14, T cells were restimulated for 5 hours with freshly prepared, peptide-pulsed FastDCs generated as described above.

### Surface and intracellular staining of T-cell responses

To measure T cell responses by flow cytometry, co-cultures of T cells with the respective peptide-pulsed DCs were maintained for 5 hours in the presence of monensin, GolgiStop and anti-CD107a-FITC. Cells were stained first with tetramer-PE (made in house) and then with anti-CD8-APC and live/dead-AF780, followed by fixation and permeabilisation (BD Cytofix/Cytoperm, 554714). For intracellular cytokine staining, antibodies against IL-2, IFNγ and TNFα were used. Tetramers were generated by UV-mediated peptide exchange of biotinylated HLA-A*02:01 monomers, followed by streptavidin-APC-conjugated tetramerisation, as previously described (*50*).

### Statistical analysis

Flow cytometric HLA class I expression was compared between untreated and IFNγ-treated conditions using a two-tailed paired Student t test on the mean of three replicates per condition for each cell line (n = 7 cell lines); P < 0.05 was considered significant, and significance is reported in the figure legend. Immunopeptidomic identifications were filtered at a 1% false discovery rate as described above; peptide and source-protein recurrence, cohort overlap and reference-database comparisons are reported as counts and percentages without inferential testing, because each specimen was analysed once. Differential expression between Ewing sarcoma and other DepMap lineages is reported as the median difference in log2(TPM+1). Immunogenicity data derive from a single experiment with two independent healthy donors; values are reported as the mean of the two donors, with representative dot plots from one donor shown, and no statistical comparison was performed.

## List of Supplementary Materials

Materials and Methods

Figs. S1 to S6

Tables S1 to S12

## Acknowledgments

Tumour samples and data were supplied by the Children’s Cancer Centre Biobank at the Murdoch Children’s Research Institute and The Royal Children’s Hospital. Establishment and running of the Children’s Cancer Centre Biobank is made possible through support by Cancer In Kids @ RCH, the Samuel Nissen Charitable Trust, the Robert Connor Dawes Foundation, Cancer Crusaders, The Royal Children’s Hospital Foundation and the Murdoch Children’s Research Institute. The authors thank the Children’s Cancer Institute Australia for providing data for this study under the Zero Childhood Cancer National Precision Medicine Program (ZERO). ZERO is led in partnership by the Children’s Cancer Institute and the Kids Cancer Centre at Sydney Children’s Hospital, Randwick. All proteomic analyses were conducted at the High-Precision Biomarker Discovery node of the Monash Proteomics and Metabolomics Platform, where infrastructure enabled by Bioplatforms Australia and the National Collaborative Research Infrastructure Strategy was used. Additional support was provided by Monash eResearch capabilities, including Research Data Storage and the Nectar Research Cloud. The authors used a large language model to assist with code writing and to improve the language and readability of the manuscript, and to generate the heatmaps in Fig. 5 from flow cytometry data analysed by the authors in FlowJo v10.10.1; the authors reviewed and edited all output and take full responsibility for the content of this publication.

## Funding

National Health and Medical Research Council grant GNT2019729 (PF)

Medical Research Future Fund grant NCRI000108 (PF)

Victorian Government (PF)

Tour de Cure Australia and Team Cade (PF, GH)

Dr. Leopold und Carmen Ellinger Foundation (TGPG)

European Research Council grant CANCER-HARAKIRI 101122595 (TGPG)

My Room Children’s Cancer Charity Laboratory Support

My Room Childhood Cancer Charity Research Fellowship (JEC)

Victorian Government Operational Infrastructure Support Program

SH is the Taube Distinguished Scholar for Pediatric Immunotherapy at Stanford University School of Medicine

Views and opinions expressed are those of the authors only and do not necessarily reflect those of the European Union or the European Research Council. Neither the European Union nor the granting authority can be held responsible for them. The contents of the article are solely the responsibility of the participating institutions and individual authors and do not reflect the views of the funding agencies.

## Author contributions

Conceptualization: PF, JEC

Methodology: GH, NPJ, TS, TCCLKS, ET, GG, LT, RS, SH, PF

Investigation: GH, NPJ, TS, LT

Resources: LEL, TGPG, RS, JEC, PF

Data curation: GH, TS, ET, GG, TCCLKS

Formal analysis: GH, NPJ

Visualization: GH, NPJ

Funding acquisition: PF, JEC

Project administration: PF

Supervision: PF, JEC, SH

Writing – original draft: GH, PF

Writing – review and editing: GH, NPJ, TS, TCCLKS, ET, GG, LT, LEL, RS, TGPG, SH, JEC, PF

## Data and materials availability

All other data needed to evaluate the conclusions of this paper are present in the paper or the Supplementary Materials. Patient tumour specimens were obtained under a material transfer agreement with the Children’s Cancer Centre Biobank and are available from the biobank subject to that agreement and ethics approval. Cell lines were obtained from the sources named in Materials and Methods.

