## Supplementary Material for "Direct HLA class I immunopeptidomics identifies recurrent, immunogenic canonical and cryptic peptides in Ewing sarcoma"

Corresponding author. Email: pouya.faridi@monash.edu

**This PDF file includes:**

Figs. S1 to S6

Captions for tables S1 to S12

**Other supplementary material for this manuscript includes the following:**

Tables S1 to S12 (Excel workbook)

**Supplementary Figures**

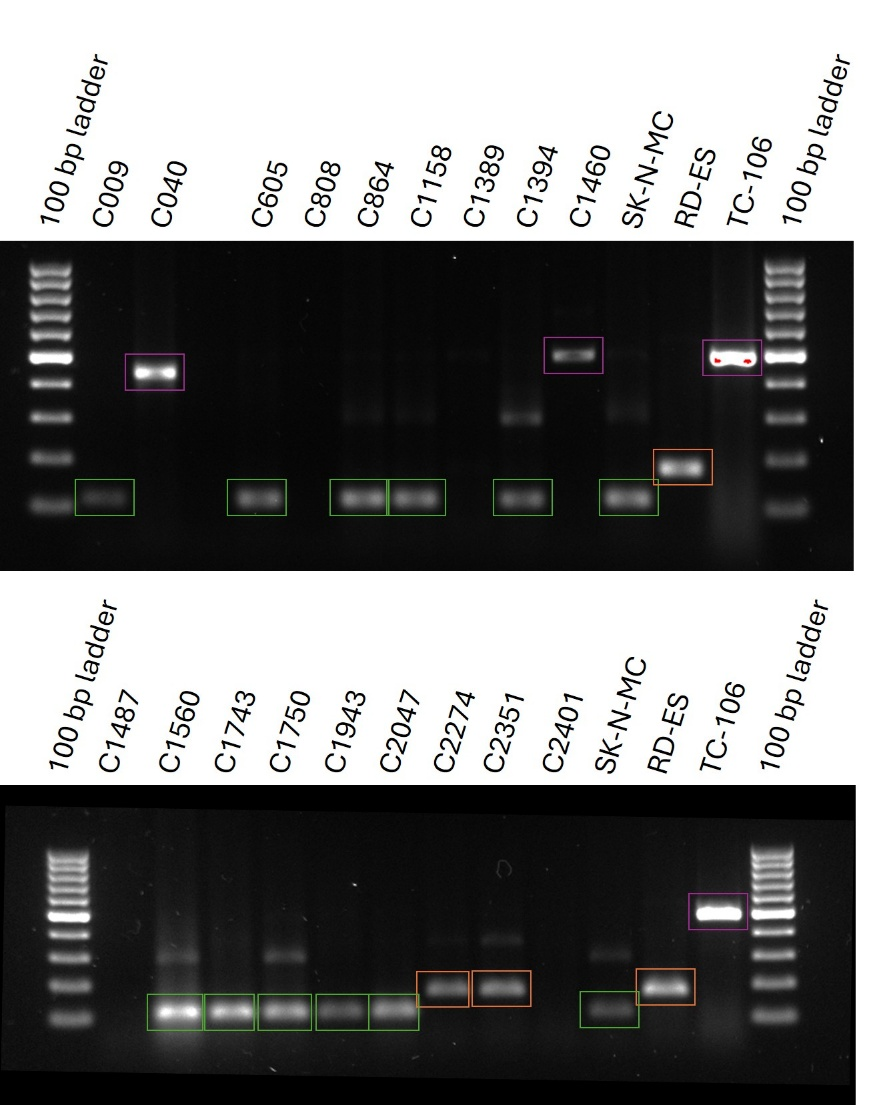

**Fig. S1. Detection of EWSR1::FLI1 type 1, EWSR1::FLI1 type 2 and EWSR1::ERG fusions in the Ewing sarcoma patient cohort.** PCR assays on 19 patients targeting EWSR1::FLI1 type 1, EWSR1::FLI1 type 2 and EWSR1::ERG fusion transcripts were performed and verified by gel electrophoresis. EWSR1::FLI1 type 1 was identified by an amplicon of approximately 110 bp (green), EWSR1::FLI1 type 2 by approximately 176 bp (orange) and EWSR1::ERG by approximately 488 bp (purple). None of the three targeted fusions was detected in C808 and C1487, and C1389 carried an EWSR1::FLI1 fusion whose type could not be determined.

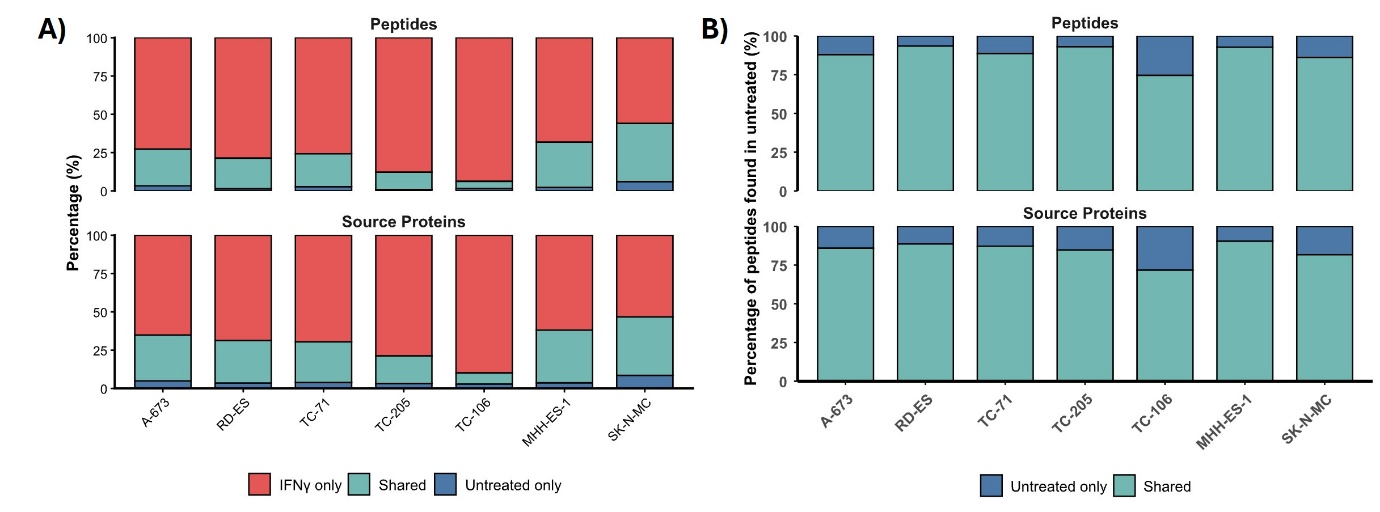

**Fig. S2. Effect of interferon-γ treatment on the HLA class I immunopeptidome of patient-derived Ewing sarcoma cell lines.** (A) Proportion of identified HLA class I peptides and source proteins unique to, or shared between, untreated and IFNγ-treated conditions for each cell line. (B) Proportion of peptides and source proteins identified in untreated samples that remained detectable after IFNγ treatment, illustrating the extent to which IFNγ expands the detectable HLA class I repertoire.

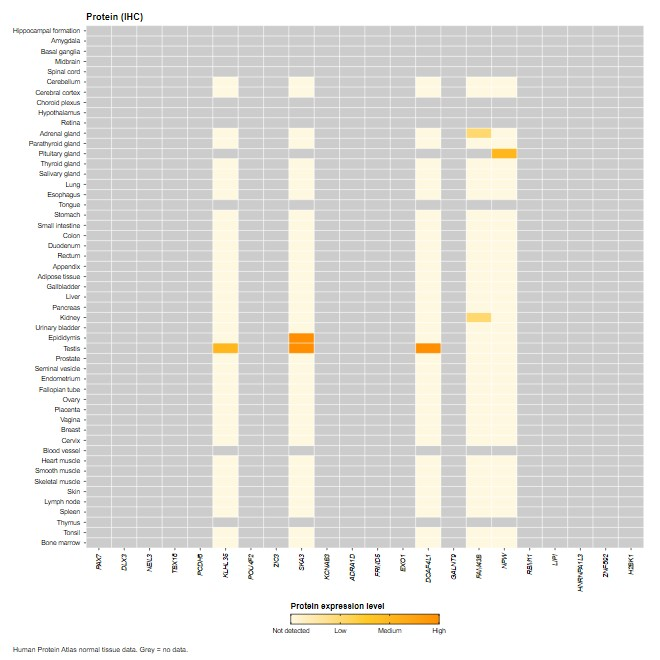
**Fig. S3. Evaluation of recurrent canonical source proteins using the Human Protein Atlas.** Recurrent canonical source proteins absent from the HLA Ligand Atlas were evaluated for healthy tissue expression using the Human Protein Atlas. Only proteins with no, low or restricted expression are shown (n = 22). Protein expression was determined by immunohistochemistry and is displayed as the highest staining level reported for each gene and tissue (not detected, low, medium or high). Grey tiles indicate no data.

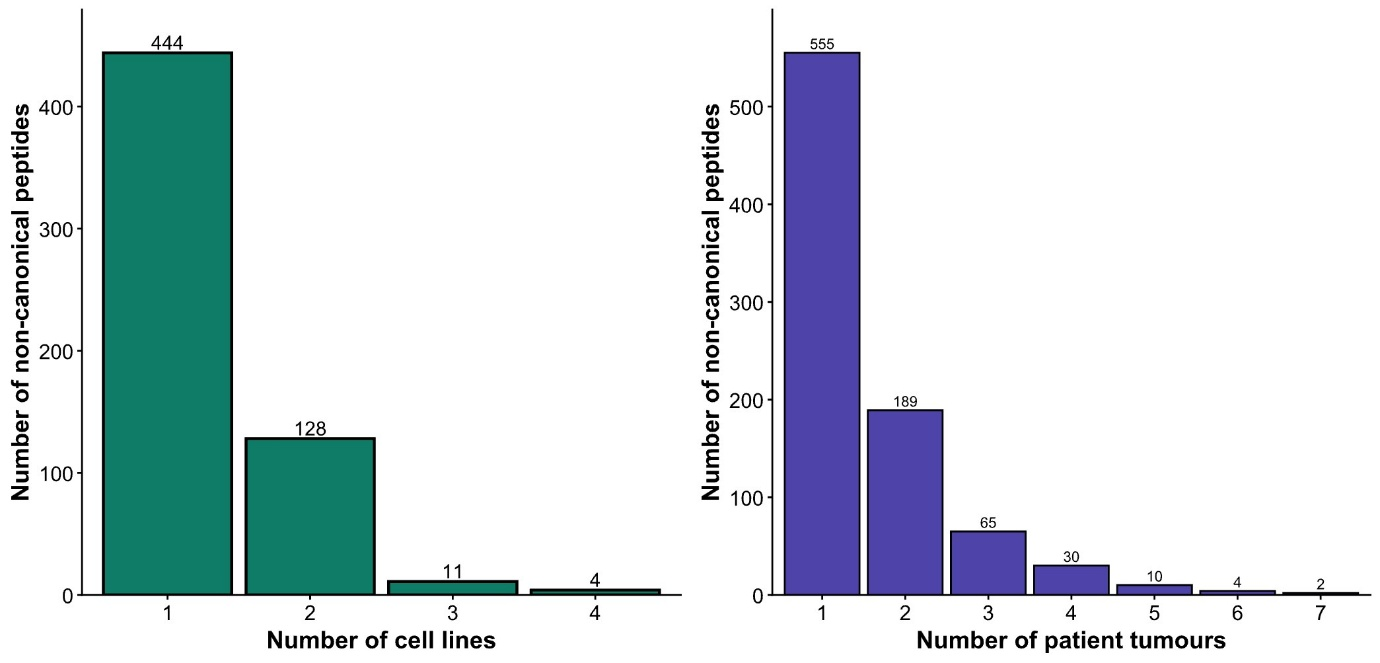

**Fig. S4. Prevalence of non-canonical peptides across the Ewing sarcoma cell line (n = 7) and patient tumour (n = 20) cohorts.** Numbers indicate how many non-canonical peptides were detected in a given number of samples. The maximum number of samples in which any single peptide was detected was four for cell lines and seven for patient tumours.

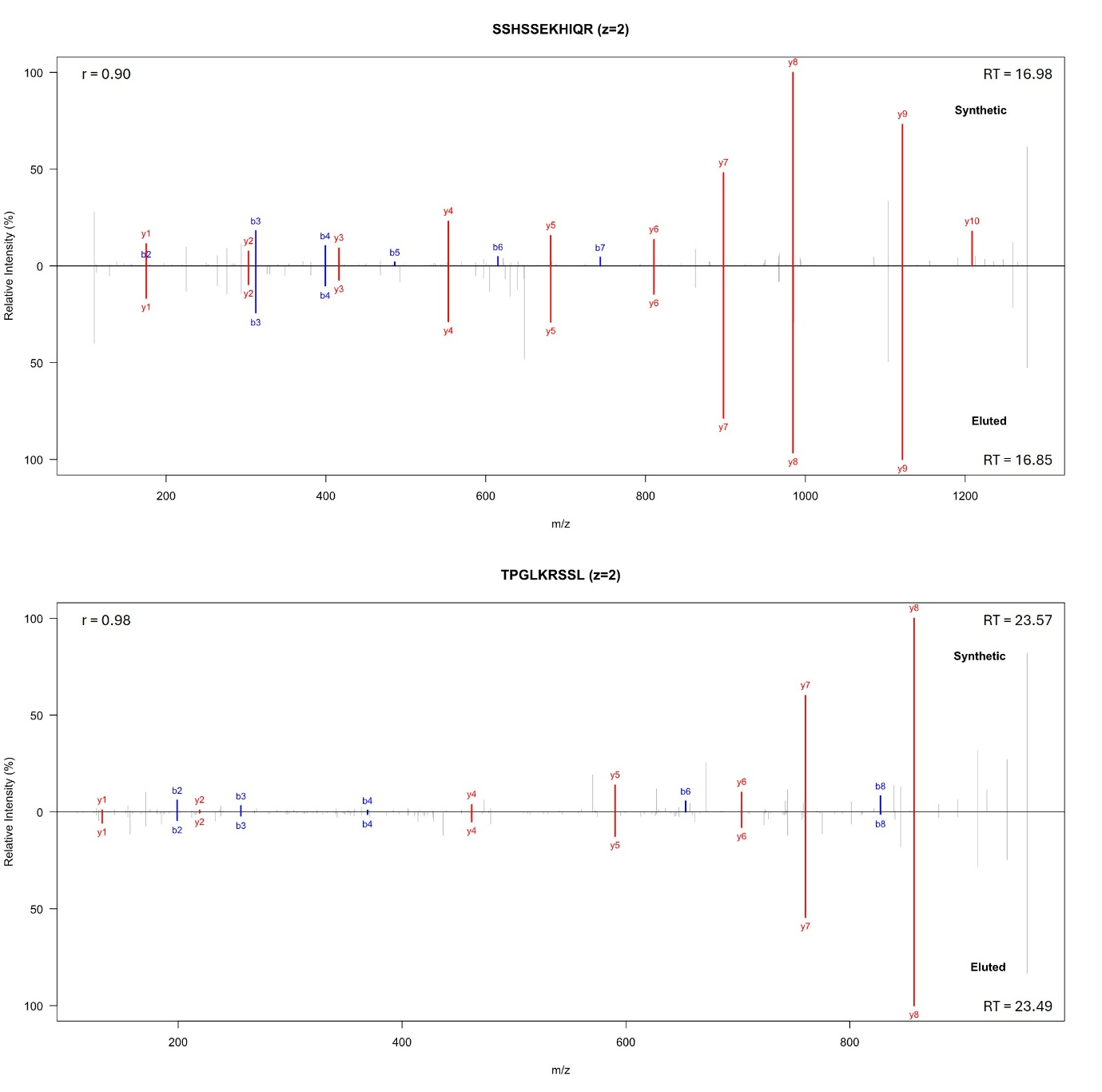

**Fig. S5. Spectral validation of neotranscript-derived peptides against synthetic references.** MS/MS spectra of SSHSSEKHIQR (upper) and TPGLKRSSL (lower), detected in TC-71 and A-673 respectively. In each pair, the upward spectrum is the synthetic light peptide and the downward spectrum is the corresponding endogenous eluted peptide. Retention time (RT) is given in minutes and matched b- and y-ions are highlighted in blue and red, respectively. The squared Pearson correlation coefficient (r2) was calculated from the intensities of matching b- and y-ions to assess spectral similarity.

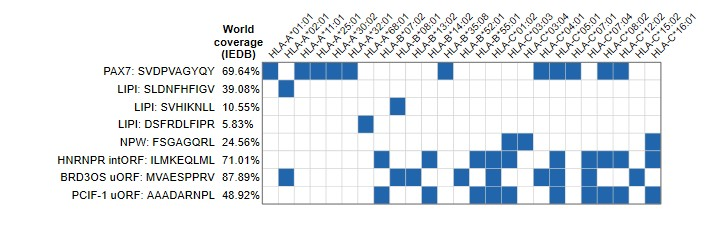

**Fig. S6. HLA assignments and estimated population coverage of prioritised canonical and non-canonical peptides.** Predicted HLA class I assignments for each prioritised peptide across the HLA-A, -B and -C alleles shown. Blue shading represents an eluted ligand rank of 2% or lower predicted by NetMHCpan 4.1, indicating a binder to the corresponding allele. World coverage is the estimated percentage of the world population carrying at least one of a peptide's assigned alleles, calculated with the IEDB Population Coverage tool.

**Supplementary Tables**

Tables S1 to S12 are provided as a separate Excel workbook, one table per worksheet.

**Table S1.** Summary of patient-derived Ewing sarcoma cell lines (n = 7) and patient tumour specimens (n = 20).

**Table S2.** PCR thermocycler conditions for amplifying the fusion breakpoint region amplicon.

**Table S3.** Primers for detecting EWSR1::FLI1 type 1, EWSR1::FLI1 type 2 and EWSR1::ERG breakpoint regions.

**Table S4.** All 8- to 12-mer peptides detected across seven patient-derived Ewing sarcoma cell lines.

**Table S5.** All 8- to 12-mer peptides detected across 20 Ewing sarcoma patient tumour specimens.

**Table S6.** Protein (IHC) and RNA (log2(nTPM+1)) expression in normal tissues of recurrent source proteins absent from the HLA Ligand Atlas, from the Human Protein Atlas.

**Table S7.** Median difference in RNA expression of the 22 candidate targets identified across cell lines and patient tumours.

**Table S8.** All non-canonical peptides and transcripts detected across seven patient-derived Ewing sarcoma cell lines.

**Table S9.** All non-canonical peptides and transcripts detected across 20 Ewing sarcoma patient tumour specimens.

**Table S10.** Non-canonical peptides recurrently detected in at least 2 Ewing sarcoma cell lines, annotated for detection in HLA Ligand Atlas healthy tissues (n = 29).

**Table S11.** Non-canonical peptides recurrently detected in at least 3 Ewing sarcoma patient tumour specimens, annotated for detection in HLA Ligand Atlas healthy tissues (n = 29).

**Table S12.** Recurrent non-canonical peptides absent from the HLA Ligand Atlas in Ewing sarcoma cell lines and patient tumours (n = 174 unique peptides).
